# Enveloped delivery vehicles enable efficient genome editing of human pancreatic islets

**DOI:** 10.64898/2026.12.23.776146

**Authors:** Suvi Tikkakoski, Hazem Ibrahim, Safa Montazeri, Solja Eurola, Hossam Montaser, Emma Ryhänen, Sami Jalil, Rishi Banerjee, Eliisa Hietanen, Sarah Merz, Timo Keskinen, Nea Asumaa, Alba Pardo Domínguez, Jonna Saarimäki-Vire, Juhana Juutila, Emilia Kuuluvainen, Pekka Katajisto, Ville Hietakangas, Kirmo Wartiovaara, Diego Balboa

## Abstract

Genetic engineering of human stem cell-derived pancreatic islets (SC-islets) enables mechanistic studies of beta cell biology and disease, but conventional approaches require laborious modification of stem cells before differentiation. Here, we used Enveloped Delivery Vehicles (EDVs) to deliver CRISPR-Cas9 directly into terminally differentiated islet cells. This allowed multiple genes to be targeted in parallel from a single differentiation batch, with high editing efficiency and minimal toxicity. In SC-islets, we generated functional knockouts of *INS, NKX6-1* and the beta cell disallowed gene *SLC16A1* and used adenine base editing to introduce hyperinsulinism variants in *ABCC8* and *KCNJ11* and to correct a diabetes-causing *KCNJ11* variant. The same approach achieved near-complete *ABCC8* editing in a human beta cell line and primary human islets, enabling functional validation within one week. EDVs thus offer a rapid, efficient and scalable route to engineering human islets, accelerating disease modelling and the study of islet biology.

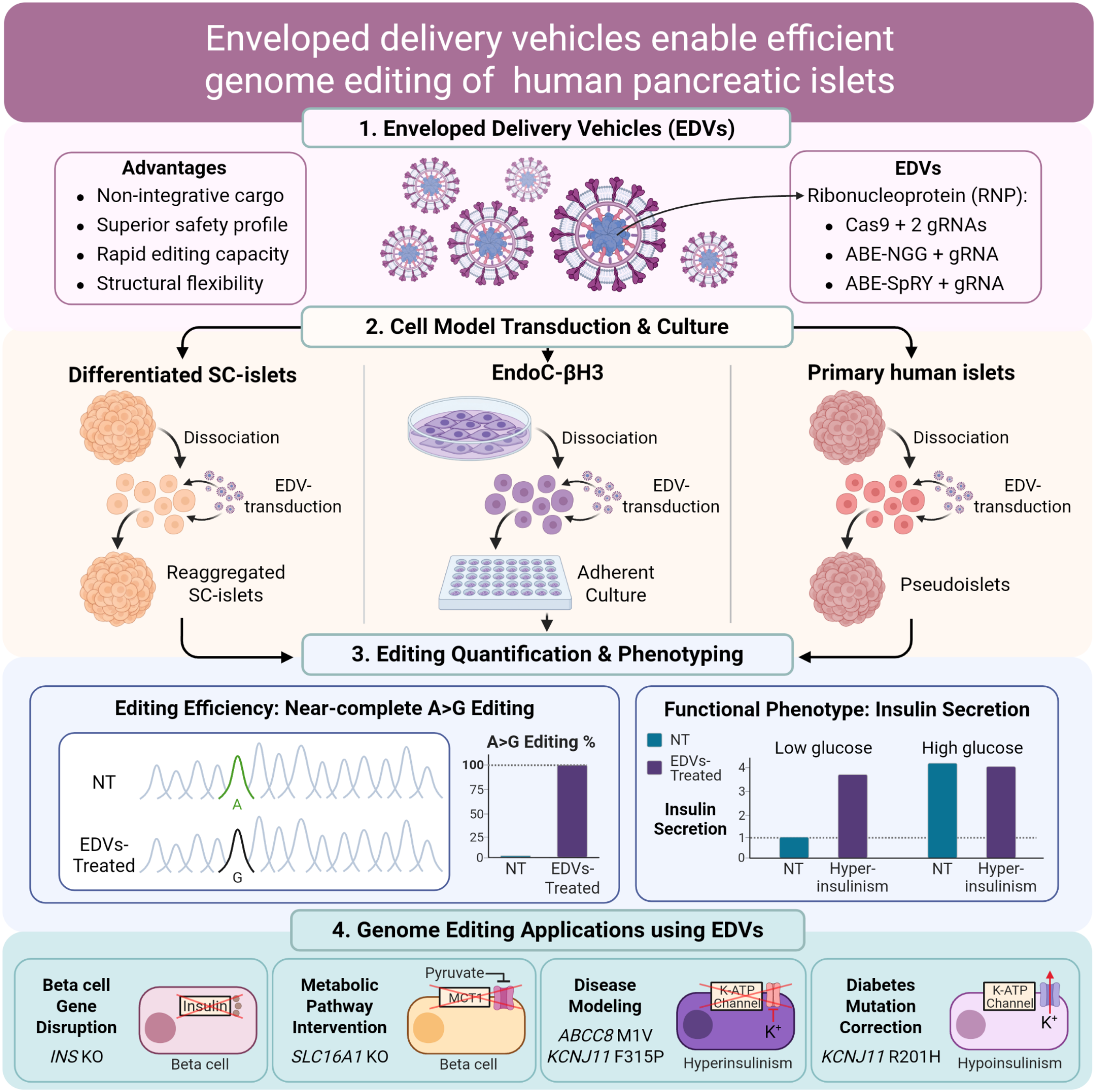

## Introduction

Generation of stem cell-derived pancreatic islets (SC-islets) from human pluripotent stem cells (hPSCs) has offered a sustainable source to study diabetes mechanisms ^1–4^. Functional SC-islets generated via a 7-stage pancreatic differentiation protocol closely resemble human primary islet cellular architecture and dynamic glucose stimulated insulin secretion (GSIS) ^1,5,6^.

Current approaches to genetically manipulate SC-islets rely on first generating hPSCs that carry the intended modifications and then differentiating them ^7,8^. However, this approach presents several technical challenges that limit its throughput.

First, hPSCs survive poorly after genome editing and are prone to genomic instability, apoptosis and unpredictable clonal selection of variants that confer growth advantage or tumorigenic properties ^9,10^.

Second, genetic manipulation of hPSCs is time-consuming and difficult to scale, while the subsequent differentiation of edited and control cell lines introduces additional experimental variability and further reduces cost-effectiveness ^11^.

Finally, genetic engineering at the stem cell stage limits the manipulation of genes essential for stem cell maintenance or pancreatic differentiation, thereby restricting the range of genes that can be investigated using this approach.

To overcome these challenges, we explored whether the generation of engineered beta cell models could be accelerated by delivering CRISPR-Cas9 tools directly to differentiated islet cells using Enveloped Delivery Vehicles (EDVs). Also known as engineered virus-like particles, EDVs rely on modified retroviral proteins encapsulating the Cas9 and guide RNA (gRNA) ribonucleoprotein (RNP) complexes in a cell membrane-derived envelope, without viral genetic material ^12–14^.

EDVs offer the main advantages of viral vectors, effective transduction of diverse cell types, without the risk of genomic integration. They mediate effective and transient Cas9 RNP delivery, up to 30-fold more efficient and 2-fold faster than electroporation, without damaging the cell membrane, making EDVs a promising tool for editing terminally differentiated, non-proliferative cells ^15^.

Here, we present the versatility of EDVs in generating various types of genetic modifications in functional SC-islets, an immortalized human beta cell line and primary human islets. We achieved efficient knockouts of crucial beta cell genes such as *INS*, and the introduction and correction of pathogenic single nucleotide variants in the ATP-sensitive potassium (KATP) channel genes *ABCC8* and *KCNJ11*.

We demonstrate that EDV-based genome editing provides an efficient alternative for the genetic manipulation of human pancreatic islet cells, overcoming key limitations of existing approaches and enabling rapid, cost-effective disease modelling and investigation of the molecular mechanisms underlying beta cell biology.

## Results

### Efficient *INS* gene knockout generation in SC-islets using enveloped delivery vehicles

Pancreatic islet beta cells are the main source of insulin in the human body, dedicated factories where this blood glucose-reducing hormone accounts for up to 50% of all mRNA transcripts and 50% of total protein synthesis demand ^16–18^.

To explore the potential of EDVs in manipulating genes that are highly expressed in human beta cells, we produced EDVs packaging SpCas9 and two gRNAs targeting the *INS* gene (Figure 1a-b, S1a,b). SC-islets reaching the final differentiation stage (stage 7 week 0, S7W0) were dissociated and transduced (insulin knockout, *INS* KO) or not (non-transduced, NT) with EDVs, reaggregated and cultured in suspension for up to four weeks prior to functional phenotyping ^1^. Viability assessments showed no significant reduction in the number of reaggregated SC-islets (Figure S1c) or changes in morphology (Figure S1d) when comparing EDV-transduced and NT SC-islets.

**Figure 1.**
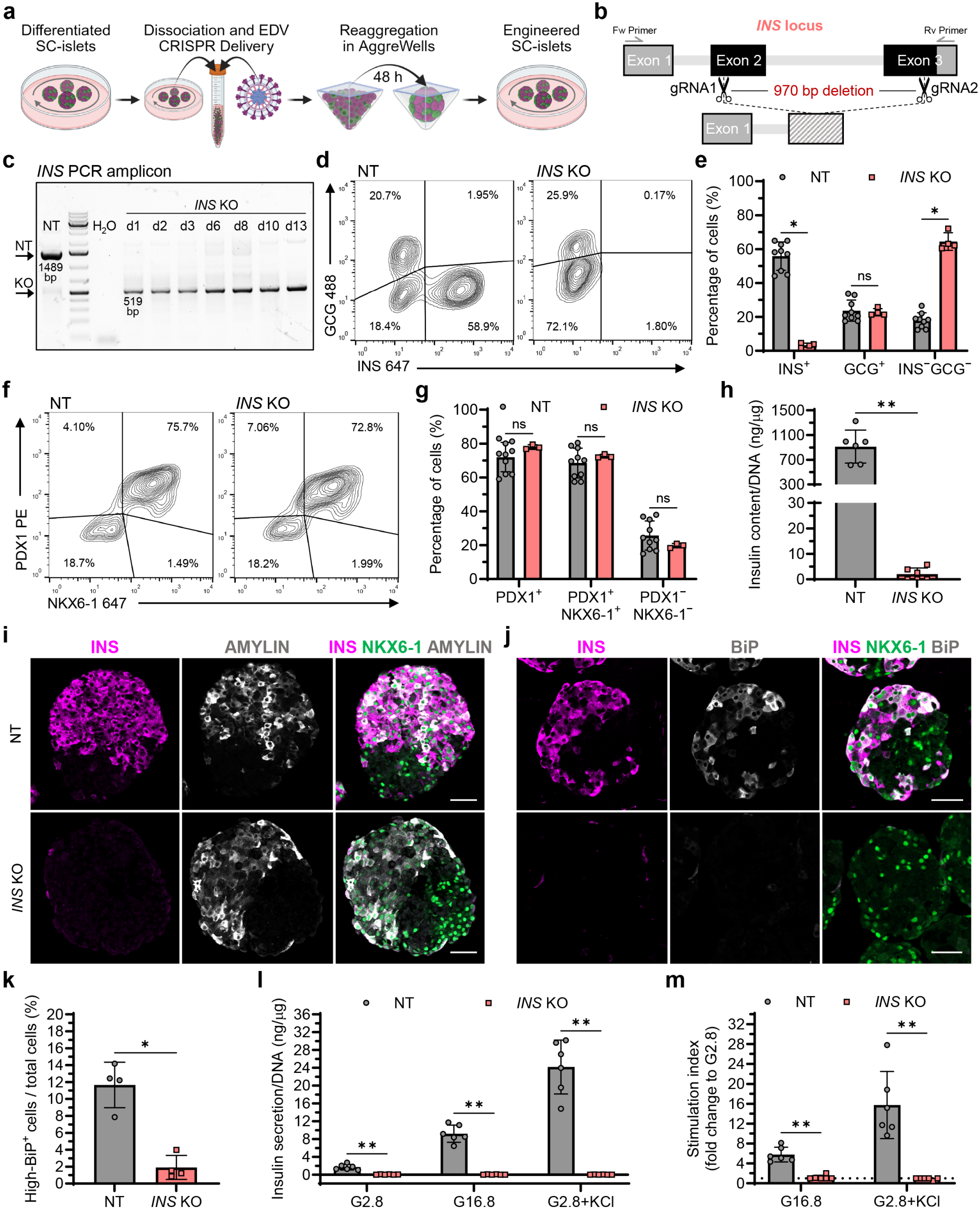
Cas9-EDV-mediated rapid and efficient knockout of *INS* gene in functional SC-islets. **a**, Experimental outline of stage 7 (S7) SC-islet engineering using EDV-mediated gene editing. Panel created using BioRender. **b**, Schematic of the *INS* locus with cutting gRNA target sites and deletion size shown. Deletion outcome is indicated as a striped box. **c**, PCR for INS gene for non-transduced (NT) and INS KO SC-islets 1 to 13 days after EDV transduction, NT control and knockout band sizes shown. **d**,**e**, Flow cytometry analysis and quantification for insulin (INS)^+^, glucagon (GCG)^+^ cells for NT and INS KO SC-islets at 4 weeks post-transduction, stage 7 week 4 (S7W4) (n = 9 for NT and n = 4 for INS KO). **f**,**g**, Flow cytometry analysis and quantification for PDX1+ and NKX6-1+ cells for NT and *INS* KO SC-islets at S7W4 (n = 10 for NT and n = 3 for INS KO). **h**, Insulin content of NT and INS KO SC-islets at S7W4 normalized to the DNA content of SC-islets (n = 6). **i**,**j**, Immunohistochemistry for INS+, AMYLIN+, NKX6-1+ and BiP+ cells for NT and *INS* KO SC-islets at S7W4. Scale bar = 50 µm. **k**, Immunohistochemistry quantification of high-BiP cells for NT and *INS* KO SC-islets at S7W4. **l**, Static glucose stimulated insulin secretion assay of NT and INS KO SC-islets sequentially contacted with low (2.8 mM) and high (16.8 mM) glucose concentrations, then membrane depolarization conditions (2.8 mM glucose + 30 mM KCl), normalized to their DNA content (n = 6). **m**, Stimulation index of high glucose (16.8 mM) and KCl depolarization (2.8 mM glucose and 30 mM KCl) presented as fold change of insulin secretion compared to the low glucose for NT and INS KO SC-islets at S7W4 (n = 6). All data are presented as mean ± SD, n indicates independent EDV-transduced SC-islets from at least 3 distinct SC-islet differentiation experiments, with statistical significance determined by Mann–Whitney test. ns, non-significant; *P < 0.05; **P < 0.01.

Genomic PCR analysis confirmed rapid *INS* gene deletion in EDV-treated SC-islets, readily detectable at day 1 post-treatment, with increasing deletion efficiency over time (Figure 1c). Flow cytometry analysis revealed a 95% depletion of INS^+^ cells in *INS* KO SC-islets (from 55% to 3% INS^+^ cells on average) compared to NT SC-islets, while no changes were detected in the proportion of GCG^+^ cells (Figure 1d,e). The proportion of cells expressing the beta cell transcription factors PDX1 and NKX6-1 was unchanged in *INS* KO SC-islets (Figure 1f,g), as was expression of the beta cell marker amylin (Figure 1i), despite a marked loss of insulin protein content (Figure 1h). The constant need for insulin biosynthesis and secretion places beta cells under a remarkable protein synthesis demand, resulting in chronic, sub-threshold endoplasmic reticulum (ER) stress ^19,20^. We observed a significant reduction in the number of cells expressing high levels of ER-stress marker BiP (HSPA5) in *INS* KO SC-islets (Figure 1j,k), indicating a drastic reduction in ER stress levels upon acute INS depletion.

In line with the near complete INS depletion, *INS* KO SC-islets presented drastically reduced insulin secretion in response to low (2.8 mM) and high (16.8 mM) glucose concentrations, or to membrane depolarization with 30 mM KCl, in a static glucose-stimulated insulin secretion assay (GSIS) (Figure 1l, m).

Next, we used EDVs to knock out *NKX6-1* in SC-islets (Figure S2a,b), a transcription factor crucial for both beta cell development and maintenance of mature beta cell identity ^21^. *NKX6-1* KO SC-islets presented a significant decrease in the percentage of NKX6-1^+^ cells compared to NT control (31% vs. 71% on average) (Figure S2c), together with a significant decrease in INS^+^ cells and increase in GCG^+^ cells (Figure S2d, e), reduced total insulin content (Figure S2f) and impaired GSIS (Figure S2g-i). This supports a requirement of NKX6-1 for the maintenance of cell identity and function in human beta cells.

Taken together, these results demonstrate that EDVs can mediate rapid and efficient deletion of highly expressed genes in SC-islets, enabling the possibility of swiftly determining their role beyond development in maintaining islet cell identity and functionality.

### Knockout of *SLC16A1* in SC-islets abrogates pyruvate-induced insulin secretion

In vitro cultured SC-islets express *SLC16A1* (encoding monocarboxylate transporter 1, MCT1), reflecting an immature fetal-like phenotype, in contrast to adult beta cells and in vivo implanted SC-islets, where *SLC16A1* gene is actively repressed (disallowed) ^1,22,23^. Failure to silence *SLC16A1* in beta cells leads to pathological insulin secretion in response to monocarboxylates, as described in individuals diagnosed with hyperinsulinism that carry rare noncoding genetic variants in the SLC16A1 promoter (Figure S3a) ^24–26^. We have recently reported a novel patient variant, a 94-bp deletion in *SLC16A1* promoter that results in increased MCT1 expression and pyruvate- and lactate-stimulated insulin secretion in patient-derived SC-islets compared to control SC-islets ^24^.

We hypothesized that transport of monocarboxylates across the plasma membrane via MCT1 may explain the observed metabolic immaturity of in vitro SC-islet beta cells ^1,27^, impairing proper glucose metabolism through reduced incorporation of glucose-derived carbons into the TCA-cycle. Previous attempts to knock out *SLC16A1* in pluripotent stem cells failed to yield any stable stem cell lines (data not shown), suggesting that MCT1 is likely essential for pluripotent stem cell metabolism, and thus can only be knocked out after terminal differentiation.

To overcome this limitation, we generated EDVs to acutely knock out *SLC16A1* in the final stage of differentiation (Figure 2a), confirming near-complete and rapid knockout of *SLC16A1* in SC-islets (Figure 2b,c). Co-staining with the cell membrane marker E-cadherin demonstrated a drastic loss of MCT1 protein expression in the membrane of *SLC16A1* KO SC-islet cells (Figure 2d). This acute MCT1 loss abrogated pyruvate-stimulated insulin secretion (PSIS) in *SLC16A1* KO SC-islets (Figure 2e,g, S3b). However, we did not observe any difference in insulin secretion in response to high glucose (Figure 2f,g, S3c), suggesting that glucose-stimulated insulin secretion is independent of MCT1.

**Figure 2.**
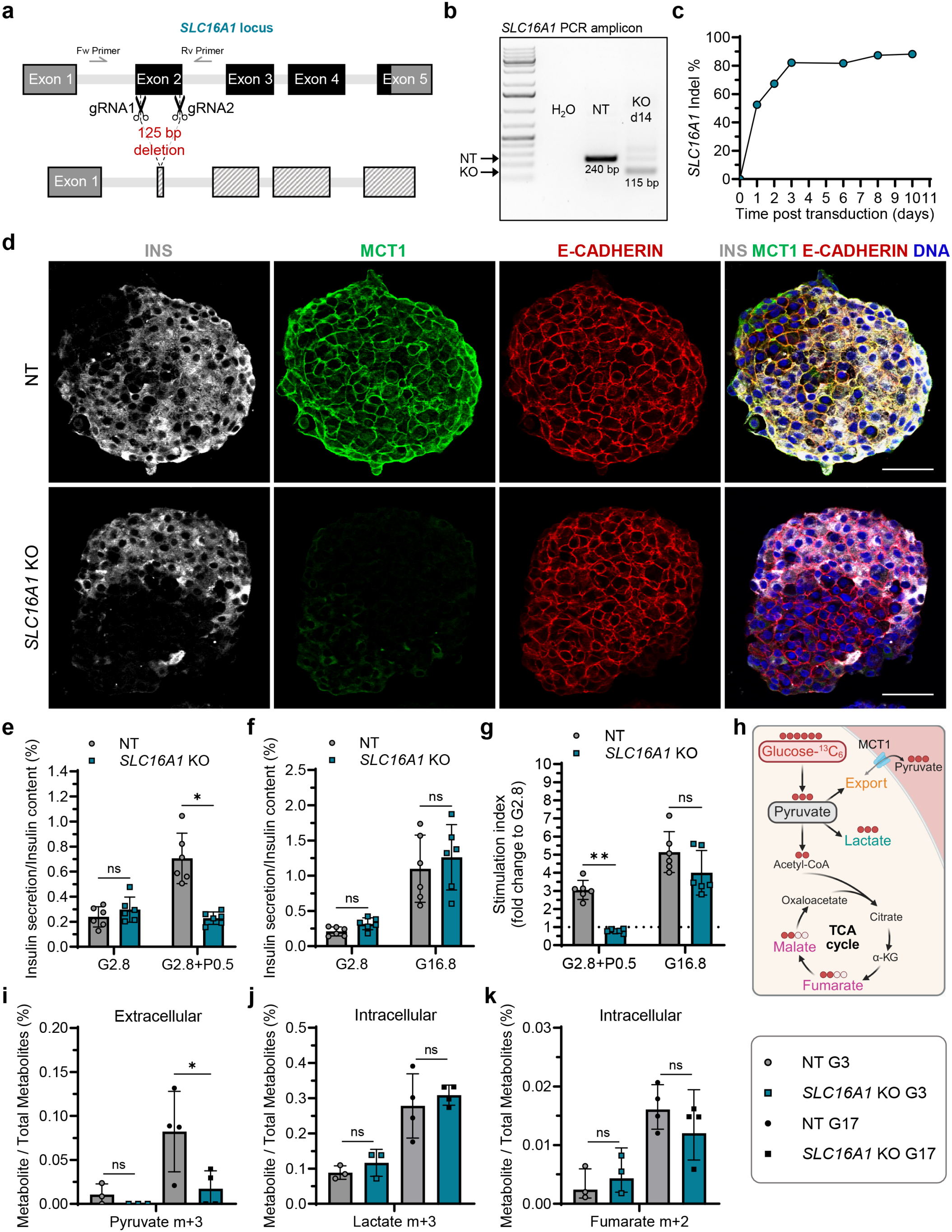
Knockout of beta cell disallowed gene *SLC16A1* in functional SC-islets abolishes pyruvate stimulated insulin secretion. **a**, Schematic of *SLC16A1* locus with cutting gRNA target sites and deletion size shown. **b**, *SLC16A1* PCR amplification for NT and *SLC16A1* KO SC-islets 14 days (d14) after EDV transduction, NT control and knockout band sizes shown. **c**, Quantification of *SLC16A1* deletion rate by indel percentage post EDV transduction. d, Immunohistochemistry for insulin (INS)+, MCT1+ and E-CADHERIN+ cells for NT and *SLC16A1* KO SC-islets at stage 7 week 2 (S7W2). Scale bar = 50 µm. **e**, Static pyruvate stimulated insulin secretion assay of NT and *SLC16A1* KO SC-islets at stage 7 week 4 (S7W4) sequentially contacted with low glucose concentration (2.8 mM) and low glucose + sodium pyruvate (0.5 mM) normalized to the insulin content of SC-islets (n = 6). **f**, Static glucose stimulated insulin secretion assay of NT and *SLC16A1* KO SC-islets at S7W4, sequentially contacted with low (2.8 mM) and high glucose (16.8 mM) concentrations, normalized to the insulin content of SC-islets (n = 6). **g**, Stimulation index for low glucose with pyruvate (2.8 mM glucose + 0.5 mM pyruvate), and high glucose (16.8 mM), presented as fold change of insulin secretion compared to low glucose for NT and *SLC16A1* KO SC-islets at S7W4 (n = 6). **h**, Schematic of the metabolomics experiment using low (3 mM) or high (17 mM) 13C6-labelled glucose concentrations for a 60-minute exposure to determine differences in metabolic flux and pyruvate efflux between NT and *SLC16A1* KO SC-islets.The isotopologue number for each metabolite indicates the number of 13C-labelled carbons (red circles) relative to the total number of carbons (all circles). Panel created using BioRender. **i**,**j**,**k**, Percentage of metabolite normalized to the total metabolites detected within the sample for: extracellular pyruvate in the media **(i)**, intracellular lactate **(j)**, and intracellular fumarate **(k)** (n = 3; low glucose samples, n = 4; high glucose samples). All data are presented as mean ± SD, n indicates independent EDV-transduced SC-islets from at least 3 distinct SC-islet differentiation experiments, with statistical significance determined by Mann–Whitney test. ns, non-significant; *P < 0.05; **P < 0.01.

To further investigate the flux of glucose-derived carbons into the TCA cycle in MCT1-depleted SC-islets (Figure 2h), we performed stable isotope tracing with ^13^C6-glucose in *SLC16A1* KO and NT SC-islets following a 60-minute incubation with either low (3 mM) or high (17 mM) ^13^C6-glucose. The relative abundance of labelled glucose (m+6) was comparable in both extracellular media and cell lysates across treatments and glucose concentrations (Figure S3d,e), indicating comparable glucose uptake.

Under high glucose, NT SC-islets presented significantly higher levels of labelled pyruvate (m+3) in the media compared with *SLC16A1* KO SC-islets (Figure 2i), indicating MCT1-mediated pyruvate export. Within the cells, the relative abundance of labelled pyruvate (m+3, Figure S3f), lactate (m+3, Figure 2j), fumarate (m+2, Figure 2k), and malate (m+2, m+3, and m+4, Figure S3g) did not differ between *SLC16A1* KO and NT SC-islets at either glucose concentration.

These observations indicate that MCT1 loss abrogates bidirectional pyruvate transport across the plasma membrane, resulting in diminished PSIS and pyruvate export in SC-islets. While MCT1 can mediate pyruvate export under high-glucose conditions, this did not significantly alter the flux of glucose-derived carbons into the TCA cycle in our experimental setup, consistent with the GSIS results. Overall, these results suggest that *SLC16A1* repression alone may not be sufficient to improve metabolic beta cell maturation.

### Generation of congenital hyperinsulinism models via rapid introduction of pathogenic variants in functional beta cells using base editing EDVs

Congenital hyperinsulinism (CHI) is characterized by hypersecretion of insulin, leading to severe hypoglycemia. Approximately 36-70% of patients carry a loss-of-function defect in either *ABCC8* or *KCNJ11* genes encoding the KATP-channel subunit proteins SUR1 and Kir6.2. This results in permanent depolarization of the beta cell membrane, leading to constitutive insulin secretion (Figure 3a) ^28–30^.

**Figure 3.**
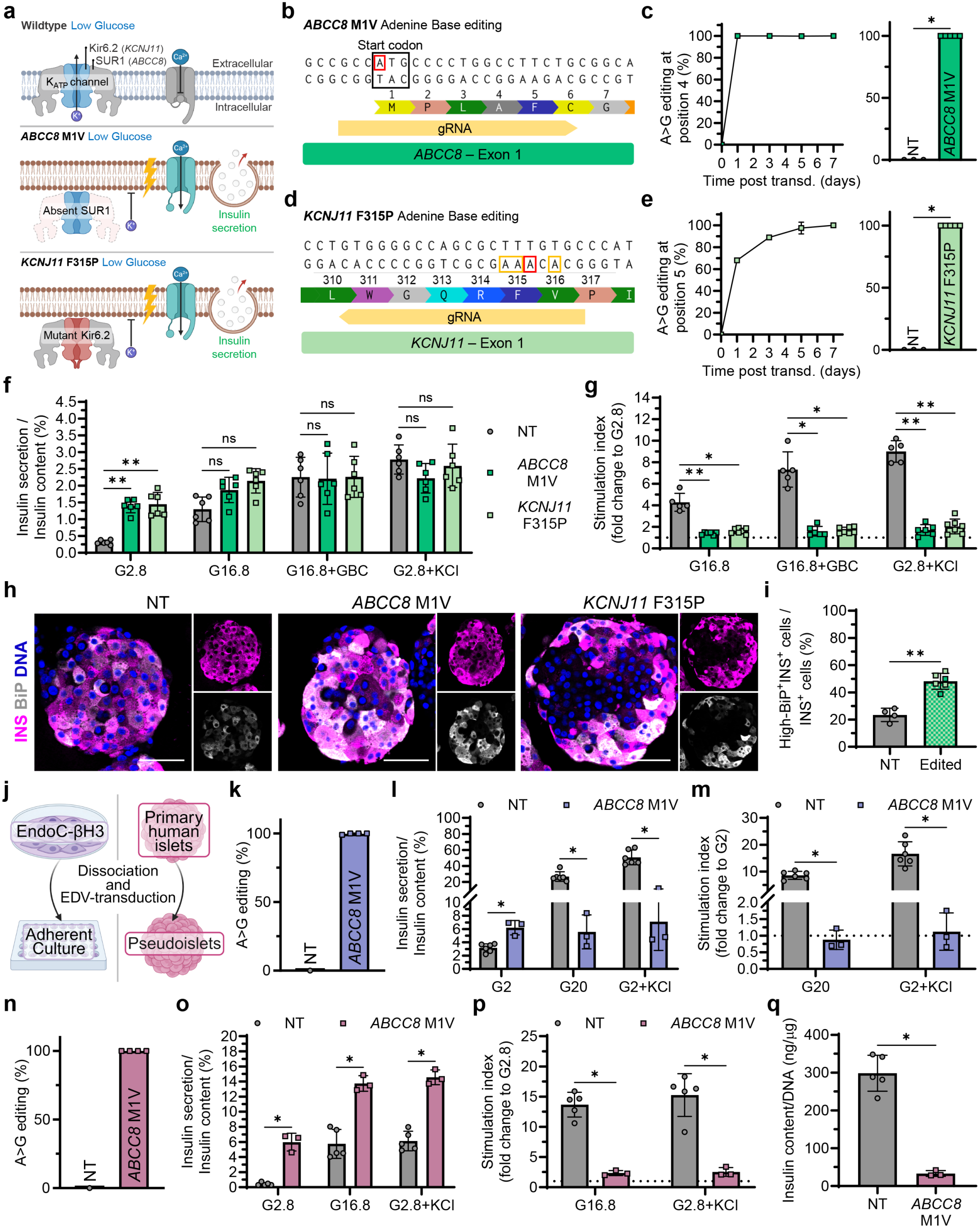
Introduction and characterization of congenital hyperinsulinism variants in human beta cells by adenine base editing. **a**, Predicted functional impact of hyperinsulinism variants *ABCC8*^M1V^ and *KCNJ11*^F315P^ on beta cell insulin secretion at low glucose concentration. Panel created using BioRender. **b**, Genomic site of the *ABCC8*^M1V^ variant, showing the gRNA binding site and the target adenine (outlined in red) for variant generation and loss of the start codon. **c**, Percentage of adenine-to-guanine (A>G) conversion rate over time, and A>G conversion efficiency at position 4 of the target sequence in *ABCC8* 7 days after EDV transduction in SC-islets (n = 5). **d**, Genomic site of the *KCNJ11*^F315P^ variant, showing the gRNA binding site and the target adenine (outlined in red) for variant generation, bystander adenines are outlined in orange. **e**, Percentage of A>G conversion rate, and A>G conversion efficiency at position 5 of the target sequence in *KCNJ11* 7 days after EDV transduction in SC-islets (n = 5). **f**, Static insulin secretion at stage 7 week 4 (S7W4) at low glucose (2.8 mM), followed by high glucose (16.8 mM), high glucose plus sulfonylurea drug glibenclamide (GBC; 100 nM) and then depolarization (2.8 mM glucose + 30 mM KCl), normalized to the insulin content of the SC-islets (n = 6). compared to low glucose for NT and *ABCC8*^M1V^ human islets (n = 3–5). **q**, Insulin content of NT and *ABCC8*^M1V^ human islets normalized to the DNA content of human islets (n = 3–5). All data are presented as mean ± SD, n indicates independent EDV-transduced cells, with statistical significance determined by Mann–Whitney test and mixed effects with Šidák correction for multiple comparisons (f, g). ns, non-significant; *P < 0.05; **P < 0.01.

We modelled CHI by introducing in homozygosity two loss-of-function genetic variants, *ABCC8*^M1V^ and *KCNJ11*^F315P 31,32^, using adenine base editing (ABE) EDVs in SC-islets (Figure 3a). ABE-EDVs achieved up to ∼100% adenine-to-guanine (A>G) conversion rates in both target loci (Figure 3b-e, S4a-f) within 1 to 5 days after EDV transduction, resulting in the efficient introduction of *ABCC8*^M1V^ and *KCNJ11*^F315P^ variants (Figure 3c,e). In the *KCNJ11* editing experiments, bystander adenine editing was observed in most of the alleles (Figure S4f), introducing a *KCNJ11*^V316A^ variant.

*ABCC8*^M1V^ and *KCNJ11*^F315P^ SC-islets secreted significantly more insulin at low glucose conditions compared to NT SC-islets (Figure 3f), reflecting functional loss of the KATP channel. Stimulation index comparisons showed only modest increases in insulin secretion in response to high glucose, glibenclamide and KCl in *ABCC8*^M1V^ and *KCNJ11*^F315P^ SC-islets, consistent with the already elevated insulin secretion under low-glucose conditions (Figure 3g).

We hypothesized that hypersecretory beta cells may present elevated insulin biosynthetic demand, increasing endoplasmic reticulum stress levels, and activation of the unfolded protein response ^33^. To explore this notion, we assessed the expression of several ER stress markers in *ABCC8*^M1V^ and *KCNJ11*^F315P^ SC-islets. Following KATP-channel inactivation, the proportion of cells with high BiP expression increased significantly compared to NT SC-islets (Figure 3h,i).

Other features of increased ER stress were also significantly elevated, such as ORP150 (Figure S5a), a chaperone protein alleviating cytotoxic effects of ER stress ^34^, and proinsulin accumulation (Figure S5b). Thus, beta cells carrying *ABCC8*^M1V^ and *KCNJ11*^F315P^ variants experience high secretory demand triggered by constant membrane depolarization, resulting in increased ER stress and proinsulin accumulation.

To demonstrate the applicability of EDVs to commercially available beta cell lines and primary islet cells, we transduced EndoC-βH3 cells and primary human islets with ABE-EDVs (Figure 3j), observing near-complete A>G editing in the *ABCC8* locus (Figure 3k,n). EDV treatment was associated with a modest reduction in EndoC-βH3 cell confluency (Figure S5c,d), whereas human islets showed no apparent changes (Figure S5e). *ABCC8*^M1V^ EndoC-βH3 and human islets displayed significantly increased insulin secretion under low glucose seven days after EDV transduction (Figure 3l,o). *ABCC8*^M1V^EndoC-βH3 showed no significant difference in insulin secretion between low- and high-glucose conditions or following KCl stimulation, in contrast to NT cells, which retained their responsiveness to these stimuli (Figure 3l,m).

In *ABCC8*^M1V^ human islets, elevated basal insulin secretion resulted in a modest response to high glucose and KCl, similar to SC-islets, reflected by a reduced stimulation index (Figure 3p), alongside diminished total insulin content (Figure 3q).

Furthermore, *ABCC8*^M1V^ human islets presented increased widespread expression of proinsulin compared to NT human islets, accompanied with beta cell nucleomegaly (Figure S5f), a feature previously reported in implanted *ABCC8*^V187D^ mutant SC-islets ^29^ and islet specimens from KATPHI patients ^35^. *ABCC8*^M1V^ human islets displayed increased proinsulin secretion under low glucose (Figure S5h) with reduced stimulated release under high glucose and KCl conditions (Figure S5i) compared to NT human islets. Total proinsulin content was significantly decreased (Figure S5j), while the proinsulin-to-insulin ratio was increased in *ABCC8*^M1V^ human islets (Figure S5k). Overall, these results indicate that constant membrane depolarization and exocytosis caused by the acute introduction of *ABCC8*^M1V^ in primary beta cells result in a depletion of stored processed insulin pools and increased secretion of unprocessed proinsulin.

Finally, we evaluated the impact of *ABCC8*^M1V^ on alpha cell function. *ABCC8*^M1V^human islets showed increased fractional glucagon release in all tested conditions (Figure S5l), with decreased stimulation indexes and a significant reduction in total glucagon content (Figure S5g,m,n).

Here, we demonstrate the rapid generation of variant-to-function experiments by precise introduction of two loss-of-function nucleotide changes in *ABCC8* and *KCNJ11* genes using adenine base editing EDVs in SC-islets, EndoC-βH3 cells and primary human islets.

These models recapitulated previously described hallmarks of CHI and enabled the detailed characterization of additional ones, such as increased ER stress, impaired insulin processing, and altered glucagon secretion.

### Precise correction of the diabetes mutation *KCNJ11*^R201H^ by base editing-EDVs restores insulin secretion in SC-islets

Gain-of-function genetic variants in the *KCNJ11* gene cause permanent neonatal diabetes mellitus (PNDM). The altered K_ATP_ channel remains continuously open, maintaining beta-cell membrane hyperpolarization, which prevents insulin secretion (Figure S6a) ^36,37^.

Here, we investigated whether a previously characterized *KCNJ11* c.602G>A (p.Arg201His) (*KCNJ11*^R201H^) genetic variant causing NDM can be corrected in functional SC-islets using adenine base editing ^29,38^. As the genomic locus of *KCNJ11*^R201H^ lacks an NGG protospacer adjacent motif (PAM) required for the binding of SpCas9, we harnessed a near PAM-less SpRY Cas9 version to target it (Figure 4a) ^39^. We differentiated a previously generated heterozygous *KCNJ11*^R201H^ stem cell line (H1 *KCNJ11*^R201H^) 30, along with a control stem cell line (H1 WT) into SC-islets and transduced them with SpRY ABE-EDVs targeting *KCNJ11*^R201H^ for correction. The percentage of G at the target site increased from ∼50% (heterozygosity) before treatment to 75% after EDV-transduction. We therefore estimated that about 50% of the cells were corrected for the *KCNJ11*^R201H^ pathogenic variant (Figure 4b, S6b).

**Figure 4.**
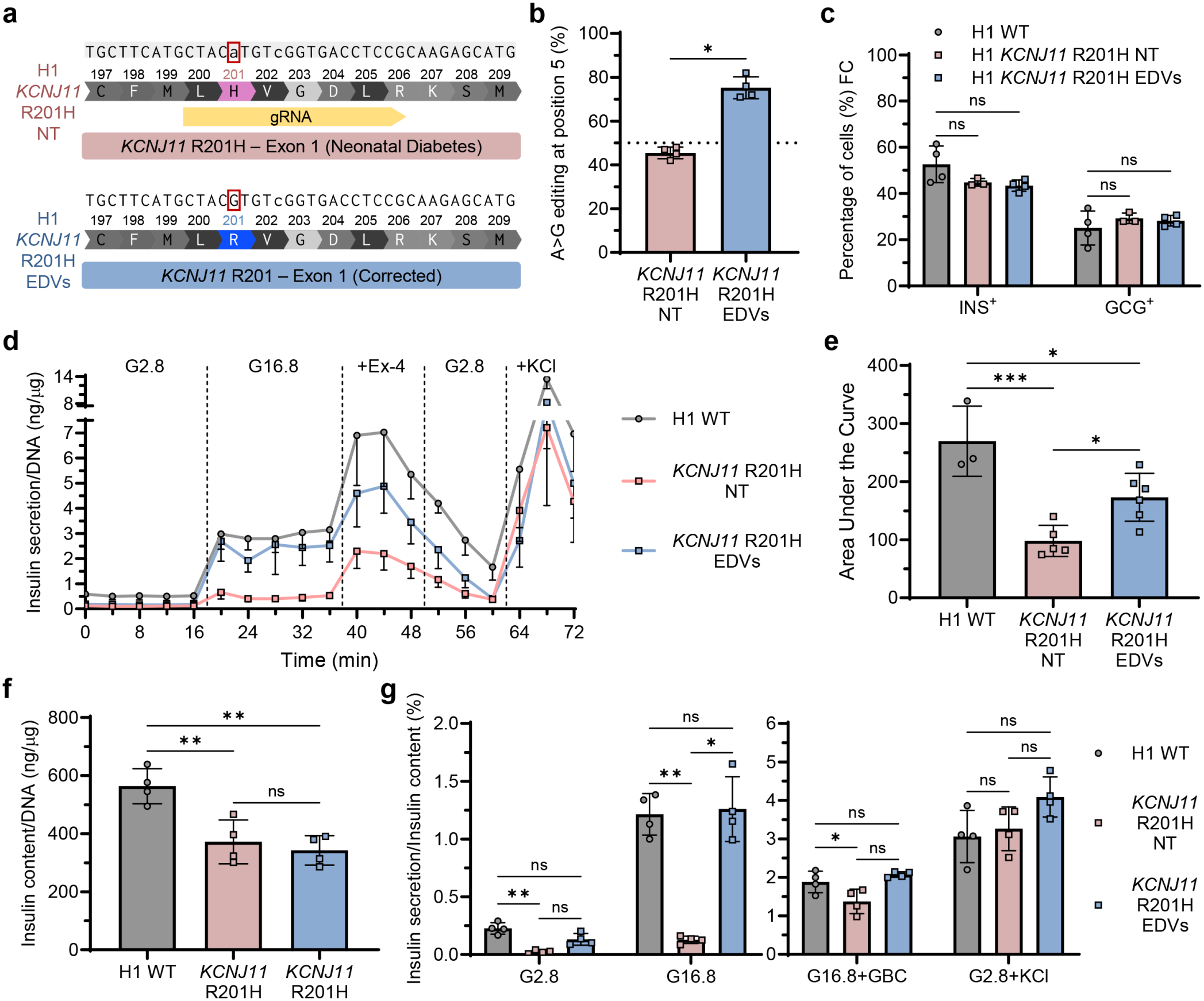
Correction of diabetes variant in ATP-sensitive potassium channel gene *KCNJ11* using EDV-mediated adenine base editing. **a**, Schematic of the genomic site of the *KCNJ11*^R201H^ variant, showing gRNA binding site and the target adenine (outlined in red). **b**, Percentage of adenine-to-guanine (A>G) conversion efficiency at position 5 of the target sequence in *KCNJ11* (n = 4). The baseline G-frequency in a heterozygote line is approximately 50% (dotted line). **c**, Flow cytometry quantification of insulin (INS)+ and glucagon (GCG)+ cells for H1 wildtype (H1 WT), NT *KCNJ11*^R201H^ and EDV-treated *KCNJ11*^R201H^ SC-islets at S7W4 (n = 3–4). **d**, Dynamic insulin secretion perifusion assay (4 min intervals) for H1 WT, NT *KCNJ11*^R201H^ and EDV-treated *KCNJ11*^R201H^ SC-islets at low glucose (2.8 mM), high glucose (16.8 mM), high glucose plus exendin-4 (12 nM) and then depolarization (2.8 mM glucose + 30 mM KCl), normalized to the DNA content of the SC-islets (n = 3–6). **e**, Quantification of the area under the curve (AUC) of (d) (n = 3–6). **f**, Insulin content of H1 WT, NT K*KCNJ11*^R201H^ and EDV-treated *KCNJ11*^R201H^ SC-islets at S7W4 normalized to the DNA content of SC-islets (n = 4). **g**, Static insulin secretion at S7W4 at low (2.8 mM) followed by high (16.8 mM) glucose, high glucose concentration plus glibenclamide (GBC; 100 nM), and then membrane depolarization (2.8 mM glucose + 30 mM KCl) for NT and EDV-treated *KCNJ11*^R201H^ SC-islets at S7W4 (n = 4). All data are presented as mean ± SD, n indicates the number of independent EDV-transduced SC-islets, with statistical significance determined by Mann–Whitney test and mixed effects with Šidák correction for multiple comparisons (c,g), one-way ANOVA (e,f). ns, non-significant; *P < 0.05; **P < 0.01; ***P < 0.001.

EDV-transduced and non-transduced (NT) *KCNJ11*^R201H^ SC-islets showed similar islet numbers (Figure S6c) and similar proportions of INS+ and GCG+ cells (Figure 4c, S6d). Functionally, EDV-treated *KCNJ11*^R201H^ SC-islets closely recapitulated the secretory dynamics of control SC-islets, displaying significantly increased insulin secretion in response to high glucose in both dynamic (Figure 4d,e) and static (Figure 4g) assays. These results demonstrate that restoring KATP channel function rescued channel activity without affecting insulin content (Figure 4f).

In summary, we establish ABE-EDV-mediated genome editing as an efficient strategy to correct the neonatal diabetes-causing *KCNJ11*^R201H^ variant and restore insulin secretion in functional SC-islets in vitro.

## Discussion

Here, we demonstrate the efficiency and versatility of EDV-based delivery of CRISPR-Cas9 tools to genome edit pancreatic islet cells, including SC-islets, EndoC-βH3 cells and primary human islets. We utilized Cas9-EDVs to rapidly and efficiently generate knockouts of the highly expressed beta cell gene *INS*, transcription factor *NKX6-1*, and the disallowed gene *SLC16A1*. Additionally, we introduced and corrected pathogenic variants in the K_ATP_ channel genes *ABCC8* and *KCNJ11*, enabling the modelling of hyperinsulinism and diabetes, and the functional restoration of insulin secretion in disease-modelled SC-islets.

Genetic manipulation of SC-islets has largely relied on genome editing at the stem cell stage, either through the generation of individual knockout lines ^11^ or inducible Cas9 systems enabling multiplexed perturbations and genetic screens ^40–42^. Although these approaches have advanced our understanding of beta cell development and function, they require genetic manipulation before differentiation, limiting the direct interrogation of genes in terminally differentiated SC-islets. More recently, CRISPR-Cas9 editing has been achieved in human beta cell lines through Cas9 RNP delivery ^43,44^, while lentiviral CRISPR screens have enabled systematic identification of regulators of human beta cell function ^45^. Similarly, a few studies have demonstrated the feasibility of Cas9 genome editing in primary human islets through lentiviral delivery or electroporation of Cas9 RNPs ^46,47.^ Nevertheless, these strategies have focused on gene disruption rather than precise nucleotide modifications and face important limitations when working with scarce and fragile cells (e.g. SC-islets and primary human islets), including variable editing efficiencies and significant delivery-associated cytotoxicity. Thus, there is a clear need for efficient and well tolerated genome editing approaches, such as EDVs, that enable direct, rapid and precise genome editing in differentiated islet cells.

We describe how EDVs facilitate the rapid generation of *INS* KO SC-islets exhibiting near-complete loss of insulin expression, while retaining key beta cell markers and transcription factors, including amylin, NKX6-1 and PDX1. *INS* KO SC-islets also displayed reduced expression of the ER stress marker BiP, demonstrating the impact of insulin biosynthetic demand in eliciting chronic ER stress in beta cells, recapitulating previous observations in an acute insulin gene knockout mouse model ^20^. Also, EDV-mediated depletion of the key beta cell transcription factor NKX6-1 compromised beta cell function and identity, as evidenced by reduced INS+ cells and increased GCG+ cells. These findings suggest that NKX6-1 deficiency promotes a shift towards an alpha cell-like identity, consistent with earlier findings in mice ^48^.

We observed a loss of pyruvate-stimulated insulin secretion and pyruvate export in *SLC16A1* KO SC-islets, while glucose stimulated insulin secretion, glucose uptake and the incorporation of glucose-derived carbons in glycolytic and TCA-cycle intermediates was not enhanced. We conclude that acute loss of MCT1 is not sufficient to improve the glucose metabolism of SC-islets, and hypothesize that either repression of other disallowed genes, such as *HK1* or *LDHA*, or upregulation of other beta cell maturation regulators may be required ^6^.

EDV-delivered adenine base editors efficiently introduced the hyperinsulinism mutations in SC-islets, EndoC-βH3 beta cell line and human primary islets, allowing us to recapitulate and study novel aspects of CHI, such as increased ER stress levels, altered proinsulin processing and dysregulated glucagon secretion.

Furthermore, we employed SpRY ABE-EDVs to correct a diabetes-causing mutation in *KCNJ11*^R201H^ SC-islets, demonstrating a functional restoration of the insulin secretion defect. Despite achieving a moderate A>G conversion rate using SpRY ABE in comparison to SpCas9 ABE (i.e. about 50% of the cells), we observed remarkable improvement in glucose stimulated insulin secretion levels, closely matching control SC-islets, which could be partially explained by the electrical coupling of corrected and non-corrected beta cells ^49,50^.

EDV-mediated genome editing presents several limitations. First, modelling of heterozygous genetic variants remains challenging, as both alleles are susceptible to editing. Second, adenine base editing presented here is restricted to A-to-G conversions. Alternative base editors or prime editing technologies could be leveraged to engineer the genome in more versatile ways, including the introduction and repair of point mutations and indels. Third, EDV-mediated perturbation of essential genes may be limited by potential effects on the viability or function of HEK293T producer cells. Finally, we observed variable editing efficiencies, likely reflecting differences in editing mechanisms, gRNA binding, chromatin accessibility and cellular DNA repair pathways ^51^. SpCas9 induces double-strand breaks, predominantly repaired through non-homologous end joining that generates indels, while base editors enable precise nucleotide substitutions through DNA nicking ^52^. Notably, editing outcomes can evolve over time, particularly in post-mitotic cells, where Cas9-induced indels may accumulate over prolonged periods ^53^.

Direct genome editing of functional islet cells offers a potentially more reliable approach to disease modelling by enabling the investigation of acute genetic perturbations in diverse human cellular models and independently of their developmental role on pancreatic islet differentiation. For instance, we have previously modelled CHI by introducing the *ABCC8*^V187D^ mutation into hPSC before differentiation, resulting in SC-islets with increased beta cell proliferation ^29^. However, whether these phenotypes arose directly from K_ATP_ channel dysfunction or from altered developmental processes remains unclear. Importantly, this strategy could be broadly applicable to modelling genetic disorders affecting mature islet cell function and be particularly valuable to set up variant-to-function experiments, assessing the functional consequences of variants of uncertain significance (VUS) associated with diabetes and other metabolic disorders.

Collectively, we present a strategy for direct genome editing of islet cells through EDV-mediated delivery of CRISPR-Cas9 tools. This approach enables transient, well-tolerated and efficient editing across SC-islets, immortalized beta cell lines and primary human islets, with substantial time and resource advantages over conventional hPSC genome editing. Because multiple independent genetic perturbations can be generated in parallel from a single SC-islet differentiation or primary islet batch, editing timelines are shortened and experimental consistency and cost-efficiency are improved.

EDV-mediated editing therefore provides a versatile and scalable way to interrogate the molecular mechanisms governing islet cell function, accelerating the generation of human disease models and advancing our understanding of islet biology and dysfunction.

## Lead contact

Requests for further information and resources should be directed to and will be fulfilled by the lead contact, Diego Balboa

## Materials availability

Plasmids to produce the EDVs described in this paper will be deposited and available from Addgene.

## Author contributions

Conceptualization, S.T., H.I. and D.B.;

Methodology, S.T., H.I., H.M., E.R., S.E. and D.B.;

Investigation, S.T., H.I., H.M., E.R., S.E., S.J., R.B., E.H., T.K., J.S.-V. and D.B.;

Writing – Original Draft, S.T., H.I. and D.B.;

Writing – Review & Editing, S.T., H.I., S.Mon., S.E., H.M., E.R., S.J., R.B., E.H., S.Merz., T.K., N.A., A.P.D., J.S.-V., J.J., E.K., P.K., V.H., K.W. and D.B.;

Funding Acquisition, H.I., K.W. and D.B.;

Resources, S.T., S.Mon., S.E., N.A., E.H., S.Merz., A.P.D. and D.B.; Supervision, D.B.

## Acknowledgements

We thank Anna Ahmala, Agnes Viherä and Sonja Huhdanpää for technical assistance with the work, and Timo Otonkoski and Väinö Lithovius for their extensive support and comments on the manuscript. This research was supported by the Early Career Researcher grant, Faculty of Medicine, University of Helsinki and Sigrid Jusélius Foundation; Academy Research Fellowship 2024, Research Council of Finland (361593); Excellence Emerging Investigator Grant, Novo Nordisk Foundation (NNF24OC0089232); Finnish Diabetes Research Foundation (A352); Sigrid Jusélius Foundation (250012 and 260014); Jane and Aatos Erkko Foundation (A828); European Foundation for the Study of Diabetes - Lilly Young Investigator Research Award Programme 2024 and Lilly European Diabetes Research Programme 2025; Wellcome Trust Collaborative Award in Science (224600/Z/21/Z); Sakari Alhopuro Foundation; MetaScale - Centre of Excellence in Metabolic Integration, Research Council of Finland (374089); DiabetesCero Foundation. S.T.: University of Helsinki Doctoral School. H.I.: Finnish-Norwegian Medical Foundation, Finnish Diabetes Research Foundation and Orion Research Foundation.

## Declaration of interests

The authors declare no competing interests.

## Materials and Methods

### Cell sources

Gesicle Producer 293T cells (#632617, Takara) were cultured on uncoated culture dishes in 10% fetal bovine serum (FBS; #A5256701, Gibco) 1% sodium pyruvate (#11360039, Thermo Fisher Scientific) + 1% MEM NEAA (#11140035, Life) + 1% Glutamax (#35050087, Life), 100 μg /mL penicillin and 100 μg/mL streptomycin (#ECB3001D, Bionordika) at 37 °C in a humidified atmosphere of 5% CO2. The cells were passaged by dissociating in TrypLE (#12563029, Thermo Fisher Scientific). Human embryonic stem cell (hESC) lines H1 (WA01, WiCell; Madison USA) and H1 KCNJ11R201H (generated using CRISPR-Cas9 system 30) were used for the generation of SC-islets. The stem cells were cultured on Matrigel-coated (#356231, Corning; USA) plates with E8 medium (#A1517001, Thermo Fisher Scientific; USA). The cells were passaged by dissociating in 0.5 mM EDTA (#15575020, Thermo Fisher Scientific) in sterile phosphate-buffered saline (PBS; #D8537, Merck). SC-islets were cultured in basal 4 medium 5 supplemented with 10 nM T3, 1 mM NAC and 0.5 µM ZM-447439. Human pancreatic islets were provided by the NIDDK-Funded Integrated Islet Distribution Program (IIDP) (RRID: SCR_014387) City of Hope, NIH grant #2UC4DK098085. Human islets were cultured for 24 h in CMRL 1066 Medium (#PAN-P04-84600, Svenska LABFAB) supplemented with 10 % FBS, 2 mM Glutamax and 100 μg/mL penicillin and 100 μg/mL streptomycin prior to EDV transduction. Human islet characteristics are described in Supplementary Table 5. EndoC-βH3 cells were purchased from Human Cell Design (#BH3-MTA3), France. EndoC-βH3 cells were cultured in AdDMEM/F12 high glucose medium (#12634010, Thermo Fisher Scientific) supplemented with 2% BSA (#68700, Proliant Health & Biologicals), 50 µM 2-Mercaptoethanol (#M3148, Sigma-Aldrich), 10 mM Nicotinamide (#481907, VWR), 5.5 µg/mL Transferrin (#T8158, Sigma-Aldrich), 6.7 ng/mL Sodium Selenite (#S1382, Sigma-Aldrich), 1% Glutamax, 100 μg/mL penicillin and 100 μg/mL streptomycin. The culture dishes were coated with DMEM (#31885-023, Thermo Fisher Scientific) supplemented with 12 µL/mL ECM gel (8-12 mg/mL), 3µL/mL Fibronectin (#F1141, Sigma-Aldrich).

### In vitro differentiation of hESCs

H1 hESCs were differentiated into stem cell-derived islets (SC-islets) using the seven-stage protocol described by Barsby et al. 5 Briefly, pancreatic endocrine differentiation was induced by recapitulating key chemical cues of pancreatic development through sequential exposure to growth factors and small molecules. Cells were maintained in planar culture during Stages 1–4 (S1–S4), transferred to AggreWell plates for aggregation during S4 day 2, and subsequently cultured in suspension during Stages 5 to 7 (S5–S7). After one day in the final S7 maturation stage, SC-islets were transduced with EDVs and cultured for up to four weeks.

### Guide RNA design

Design of gRNAs was done using Benchling (Biology Software, 2019). For gene knockouts, a dual gRNA strategy targeting exonic regions was used (exon 2 and 3 of INS; exon 2 of NKX6-1; exon 2 of SLC16A1). To introduce ABCC8M1V and KCNJ11F315P mutations, and to correct the KCNJ11R201H mutation, single gRNAs were used. Single or dual gRNA were cloned into SUPERBLADE5 plasmid backbone54 as described elsewhere 55,56. All gRNA oligo sequences are shown in Supplementary Table 1 and available from Addgene (depositing ongoing). PCR primer sequences used to screen for each gene knockout and adenine base edits are provided in Supplementary Table 2.

### Plasmid Construction

The following plasmids were obtained from Addgene: SUPERBLADE5 54 (gift from Philippe Mangeot & Théophile Ohlmann & Emiliano Ricci, Addgene plasmid #134913; http://n2t.net/addgene:134913; RRID:Addgene_134913); pMD2.G (gift from Didier Trono, Addgene plasmid #12259; http://n2t.net/addgene:12259; RRID:Addgene_12259); v5 eVLP gag-pro-pol (Addgene #228466), v5 ABE8e-eVLP (#228467) and v5 Cas9-eVLP (#228468) were gifts from David Liu 14.

The v5 SpRY ABE8e-VLP plasmid was obtained through PCR-amplification of ABE8e-nSpRY from Addgene plasmid #185912 (pCMV-T7-ABE8e-nSpRY-P2A-EGFP) and Gibson cloning into v5 ABE8e-eVLP (#228467) and is available on Addgene (depositing ongoing).

### EDV production

For EDV production, Gesicle HEK293T cells were seeded in 150-mm cell culture dishes containing 20 mL complete culture medium at density of 3 × 107 cells per plate. After 16-24 h, 17 mL of fresh culture medium supplemented with 10% FBS, 1% sodium pyruvate + 1% MEM NEAA + 1% Glutamax and 1% Insulin-Transferrin-Selenium-X (ITS-X; #51500067, Thermo Fisher Scientific) was replaced. For producing Cas9-EDVs, 8 800 ng of gRNA plasmid was mixed with 2 250 ng v5 MMLV Gag–Cas9, 6 750 ng v5 Gag-Pol, and 800 ng VSV-G (pMD2.G) plasmids in 1 mL of Opti-MEM (#11524456, Thermo Fisher Scientific). For producing ABE-EDVs, 8 800 ng of gRNA plasmid was mixed with 2 250 ng v5 MMLV Gag–ABE8e, 6 750 ng v5 Gag-Pol, and 800 ng VSV-G (pMD2.G) plasmids in 1 mL of Opti-MEM for each plate. For producing SpRY ABE-EDVs, 8 800 ng of gRNA plasmid was mixed with 2 250 ng v5 MMLV Gag–SpRY ABE8e, 6 750 ng v5 Gag-Pol, and 800 ng VSV-G (pMD2.G) plasmids in 1 mL of Opti-MEM for each plate.

To this mixture, PEIpro transfection reagent (#101000033, Sartorius) mixed separately with 1 mL of Opti-MEM in a ratio of 1 µg DNA:1 µL PEIpro, and complexes were allowed to form for 20 min. 2 mL of transfection mix was applied dropwise per 150-mm culture dish. After 5-6 h of incubation at 37°C, the medium was replaced with 18 mL of warm complete EDV production media consisting of DMEM (#D6546, Merck) supplemented with 5% FBS, 0.5% BSA, 1% sodium pyruvate, 1% MEM NEAA, 1% Glutamax, 1% ITS-X, and 1 mM caffeine (#C0750, Merck). Cells were allowed to produce EDVs to the culture medium first for 36 h at 37°C, 5% CO2, after which the culture medium was collected and stored at 4°C. The dishes were replaced with 18 mL complete EDV production media and EDV production was continued until 72 h time point at 37°C, 5% CO2. Culture media was collected, and the producer cell supernatants, including the EDVs were centrifuged at 300 × g for 5 min. The supernatant containing EDVs was filtered through 0.45 µm polyvinylidene difluoride membrane filter (#SLHVR33RS, Merck) to remove all cell debris.

The EDV-containing supernatant was first transferred into polypropylene tubes (#326826, Berner), followed by careful addition of 2 mL of 20% (w/v) sucrose in PBS beneath the supernatant to form a cushioning layer at the bottom of the tube. The samples were then subjected to ultracentrifugation at 175,000 × g for 2 h at 4°C using an SW 32 Ti Swinging-Bucket Rotor (Beckman Coulter). Following ultracentrifugation, the supernatant and sucrose cushion were removed, and the EDV pellet was incubated on ice for 30 min to aid resuspension. The EDV pellet was subsequently resuspended and pooled in 30–50 µL of sterile PBS and stored at −80°C.

### EDV-transduction of SC-islets, human islets and EndoC-βH3 cells

The SC-islets were dissociated and contacted with EDVs via reverse transduction. Briefly, SC-islets were collected, washed with PBS and dissociated with TrypLE for 10 min at 37°C After dissociation, the TrypLE was neutralized with DMEM, and the single cells were collected by centrifugating at 200 × g for 3 min. The cell pellet was resuspended in transduction medium consisting of CMRL 1066 Medium supplemented with 10 mM N-acetylcysteine (NAC), 8 µg/ mL polybrene, and 10 µM ROCK inhibitor Y-27632 (Ri; #S1049, Selleckchem). The same transduction medium was used for both EDV-treated and untreated control samples. The EDVs were added to the single cell suspension and plated on pretreated 24-well AggreWell 800 Microwell plates, containing 1000 µL transduction medium. The cells were allowed to form aggregates for 48 h at 37°C in a humidified atmosphere of 5% CO2. 24 h after EDV-transduction, half of the transduction media was replaced with fresh basal 4 medium supplemented with 10 mM T3, 100 mM NAC, 5 mM ZM-447439 and 5 µM Ri to alleviate cytotoxic effects of polybrene. After 48 h, the aggregates were transferred into 6-well culture dishes and cultured in suspension in basal 4 medium supplemented with 10 mM T3, 100 mM NAC and 5 mM ZM-447439.

Human islets were dissociated with TrypLE for 10 min at 37°C, after which the TrypLE was neutralized with DMEM. The cells were collected by centrifugating at 200 × g for 3 min and resuspended in human islet culture medium supplemented with 8 µg/mL polybrene. The EDV transduction protocol was followed as described for SC-islets until day 7, when the functional tests were performed.

EndoC-βH3 cells were dissociated with TrypLE for 10 min at 37°C and neutralized with DMEM. The cells were collected by centrifugating at 200 × g for 3 min and resuspended in EndoC-βH3 culture medium supplemented with 8 µg/mL polybrene. EndoC-βH3 with a cell number of 6 × 104 per condition were mixed with and without EDVs in 100 µL media and were plated on coated 96-well plates. The media was fully replaced with warm culture media 20 h post transduction, and media change was performed every two days until day 7, when the functional tests were performed.

### DNA editing analysis

DNA was collected from INS KO, NKX6-1 KO and SLC16A1 KO SC-islets 1–14 days after EDV transduction, and from ABCC8M1V, KCNJ11F315P and KCNJ11R201H 1–7 days after EDV transduction. DNA was extracted by resuspending two to four SC-islet aggregates to 50 µL of QuickExtract DNA Extraction Solution 1.0 (#QE09050, LGC Biosearch Technologies). Samples were first vortexed shortly, incubated for 2 min at 65°C, vortexed again and incubated for 15 min at 98°C. DNA samples were stored at -20°C. DNA was amplified using a PCR protocol described in Supplementary Table 3. DNA fragments in PCR products were separated by agarose gel electrophoresis. For Sanger sequencing of ABCC8M1V, KCNJ11F315P and KCNJ11R201H SC-islets, DNA was purified directly from the PCR product. For Oxford Nanopore sequencing of SLC16A1 KO SC-islets, the DNA band was cut from the gel. Sanger sequencing was analyzed by EditR, and Oxford Nanopore sequencing was followed by Geneious or CRISPResso2 analysis.

### Flow cytometry

SC-islets were dissociated with TrypLE for 10 min in a 37°C water bath, collected at 200 × g for 3 min and resuspended in 5% vol/vol FBS-PBS. The cells were dissociated into single cells by filtering through 30 µm Filcon. The cells were fixed and permeabilized using Cytofix/Cytoperm (#554714, BD Biosciences) for 30 min. The cells were incubated overnight at 4°C with primary antibodies (Supplementary Table 4) and secondary antibodies for 1 h at room temperature (RT) in Perm/Wash buffer (#554714, BD Biosciences) supplemented with 4% FBS. The flow cytometry assays were run on FACSCalibur cytometer (BD Biosciences). Data was collected with CellQuestPro v.4.0.2 (BD Biosciences) and analyzed with FlowJo v.10 (BD Biosciences).

### Immunohistochemistry

SC-islets were fixed in 4% wt/vol paraformaldehyde (PFA; #E00323, Liuoslaboratorio) overnight at 4°C. The cells were embedded in 2% wt/vol. low-melting agarose (#BP1360-100, Thermo Fisher Scientific) in PBS and finally embedded into paraffin blocks. Antigen retrieval of 5 µm deparaffinised sections was carried out using the Decloaking Chamber (Biocare Medical, DC2012-220V). For MCT1 staining, samples were processed in Tris-EDTA buffer (10 mM Tris base (#T1503, Sigma), 1 mM EDTA (#E26290, Sigma), pH adjusted with 1 M HCl to pH 9) at 95°C for 20 min and rest of the stainings in 0.1 M citrate buffer (#J63950.AP, Thermo Fisher Scientific, pH 6) at 95°C for 20 min. Sections were blocked with UltraVision Protein Block (#TA-060-PBQ, Thermo Fisher Scientific) for 10 min or 5% BSA in 0.1% vol/ vol Tween-20 in PBS for 1 h and incubated with primary antibodies diluted in 0.1% vol./vol. Tween-20 in PBS at 4°C overnight. Secondary antibody incubation was carried out for 1 h at RT, after which the samples were mounted under glass coverslips (#MCS222, Thermo Fisher Scientific) using Prolong Glass Antifade Mountant (P36984, Thermo Fisher Scientific). The stained samples were imaged with Zeiss Axio Imager 2 with ApoTome and Zen 2 software. Images were quantified using CellProfiler v4.2.8.

### Metabolomics

For metabolite tracing assays, 200 SC-islets per technical replicate were incubated in 1 mL Krebs-Ringer buffer (KRB) with 3 mM unlabelled glucose on a rotator (95 RPM, 37°C, 5% CO2) for 90 min, washed once with basal KRB, then incubated for 1 h in 0.5 mL KRB containing either low (3 mM) or high (17 mM) 13C6-glucose (Cambridge Isotope Laboratories, CLM 1396) under the same conditions. Media (50 µL) was collected into 450 µL lysis buffer (80% acetonitrile in dH2O); islets were washed twice in cold PBS and lysed in 75 µL lysis buffer by trituration and brief vortexing. Lysates and media samples were centrifuged (15,800 g, 15 min, 4°C), and supernatants transferred to MS vials for analysis.

Samples were run on a Thermo Q Exactive Focus Orbitrap mass spectrometer (Thermo Scientific) coupled to a Dionex UltiMate 3000 HPLC system (Thermo Scientific) with a ZIC-pHILIC column (150 × 2.1 mm, 5 µm; guard column 20 × 2.1 mm, 5 µm) (Merck Sequant). A linear solvent gradient was applied in decreasing organic solvent (80 %–35 %, 16 min) at 0.15 mL min–1 flow rate and 45 °C column oven temperature. Mobile phases were aqueous 200 mM ammonium bicarbonate solution (pH 9.3, adjusted with 25 % ammonium hydroxide), 100 % acetonitrile, and 100 % water. Ammonium bicarbonate solution was kept at 10 % throughout the run, resulting in a steady 20 mM concentration. Metabolites were ionized by a H-ESI source with polarity switching in full-scan mode using m/z range of 58 – 870 and resolution of 70,000 at m/z of 200 (+3400 V/−3000 V, 280°C source, 300°C ion transfer tube) and analyzed in Xcalibur 4.7.102.25 software (Thermo Scientific). Peak identity was confirmed against commercial standards (Merck, Cambridge Isotope Laboratories, Santa Cruz Biotechnology), with quality monitored via a mix of commercial standards, in-house controls, and blanks. Peak integration and isotopologue assignment used TraceFinder 4.1 SP2 (Thermo Scientific), with labeling specificity confirmed against cell line and blank controls. Metabolite abundance was expressed as a percentage of total detected metabolite peak area, or as a percentage of combined labelled and unlabelled isotopologue area where applicable.

### Static and dynamic glucose stimulated insulin-secretion (GSIS) and pyruvate stimulated secretion (PSIS) assays

For static GSIS of SC-islets and primary human islets, modified Krebs buffer (KRB) was prepared as follows: 128 mM NaCl, 5 mM KCl, 2.7 mM CaCl2, 1.2 mM MgCl2, 1 mM Na2HPO4, 1.2 mM KH2PO4, 5 mM NaHCO3, 10 mM HEPES (#L0180-100, VWR), 0.1 % BSA in deionized water. Solution was adjusted to pH 7.4 and pre-warmed to 37°C. Briefly, 50 size-matched SC-islets or primary human islets were pre-incubated in 1 mL KRB with 2.8 mM glucose in 12-well plate in rotation at 95 rev/min for 90 min at 37°C to remove residual insulin. Cells were washed with KRB and incubated sequentially with KRB with 2.8 mM glucose, 16.8 mM glucose, (16.8 mM glucose + 100 nM glibenclamide for ABCC8M1V and KCNJ11F315P) and then 2.8 mM glucose + 30 mM KCl, for 30 min respectively with 200 µL media collection after each incubation. For PSIS, SC-islets were stimulated with 2.8 mM glucose + 0.5 mM pyruvate. Secreted insulin concentrations from GSIS and PSIS assays were measured from the sample supernatants using insulin ELISA kit (#10-1113-10, Mercodia). Dynamic insulin secretion was carried out using a perifusion apparatus (PERI-4.1, Biorep Diabetes). Before each perifusion test, 30 size-matched SC-islets were picked on a previous day to 12-well plates in S7 culture medium and preincubated at 2.8 mM glucose for 90 min in the perifusion apparatus chambers prior the test. The perifusion test run was carried out with a flow rate of 0.1 mL/ min and sampling every 4 min with sequential incubations of 2.8 mM glucose, 16.8 mM glucose, 16.8 mM glucose + 12 nM exendin-4, then 2.8 mM glucose and finally 2.8 mM glucose + 30 mM KCl. Samples from each fraction collected were analyzed using human insulin ELISA kit.

For static GSIS of EndoC-βH3, the cells were pre-incubated in 100 µL KRB with 2.8 mM glucose for 90 min at 37°C. Cells were washed with KRB and incubated sequentially with KRB with 2 mM glucose, 20 mM glucose and then 2 mM glucose + 30 mM KCl, for 45 min respectively with 65 µL media collection after each incubation.

Secreted proinsulin and glucagon concentrations of human islets were measured from GSIS samples using proinsulin ELISA kit (10-1118-01, Mercodia) and glucagon ELISA kit (#10-1271-01, Mercodia). After each assay, the SC-islets, EndoC-βH3 and human islets were collected for total DNA and insulin content analysis for normalizing secretion samples. DNA measurement was performed using FluoReporter Blue Fluorometric dsDNA Quantitation kit (Invitrogen).

### Data collection, quantification and statistical analysis

All data was collected from at least three independent EDV-transduction experiments. Morphological, immunostainings and flow cytometry individual panels are representative of reproducible observation from independent experiments and are presented with their corresponding quantification results. The statistical methods employed are described in the respective figure legends. Data plots generation and statistical analysis were performed using GraphPad Prism 11.1.

### Drawings and Schematics

BioRender was used to create the graphical abstract and figure panels under a BioRender Academic Publication License.

---

**Figure S1.**
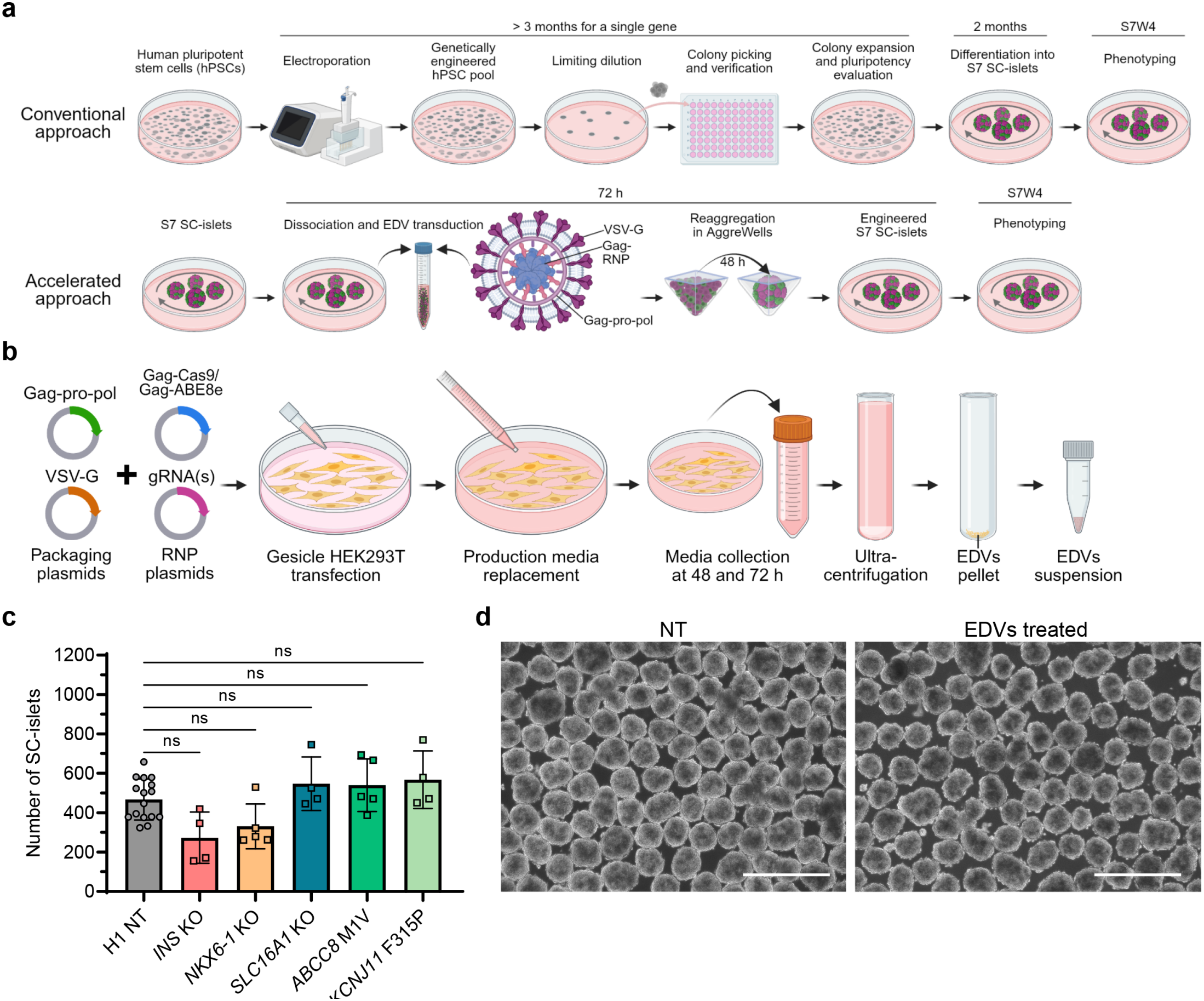
Overview of the EDV-based genome-editing workflow, EDV production, and characterization of engineered stem cell-derived islets. **a**, Workflow description of SC-islet engineering for both conventional approach with human pluripotent stem cell (hPSC) genome editing or new accelerated approach with direct editing of stage 7 (S7) SC-islets with estimated timelines. Panel created using BioRender. **b**, Schematic of enveloped delivery vehicle (EDV) production protocol. Panel created using BioRender. **c**, Quantification of the number of SC-islet aggregates after each genome editing experiment in comparison to NT reaggregated SC-islets. SC-islets were counted using CellProfiler software (v. 4.2.8). All data are presented as mean ± SD, n indicates independent EDV-transduced SC-islets, with statistical significance determined by Kruskal-Wallis test. **d**, Brightfield image of NT and EDV-treated (*SLC16A1* KO) SC-islets at S7W2, Scale bar = 500 µm.

**Figure S2.**
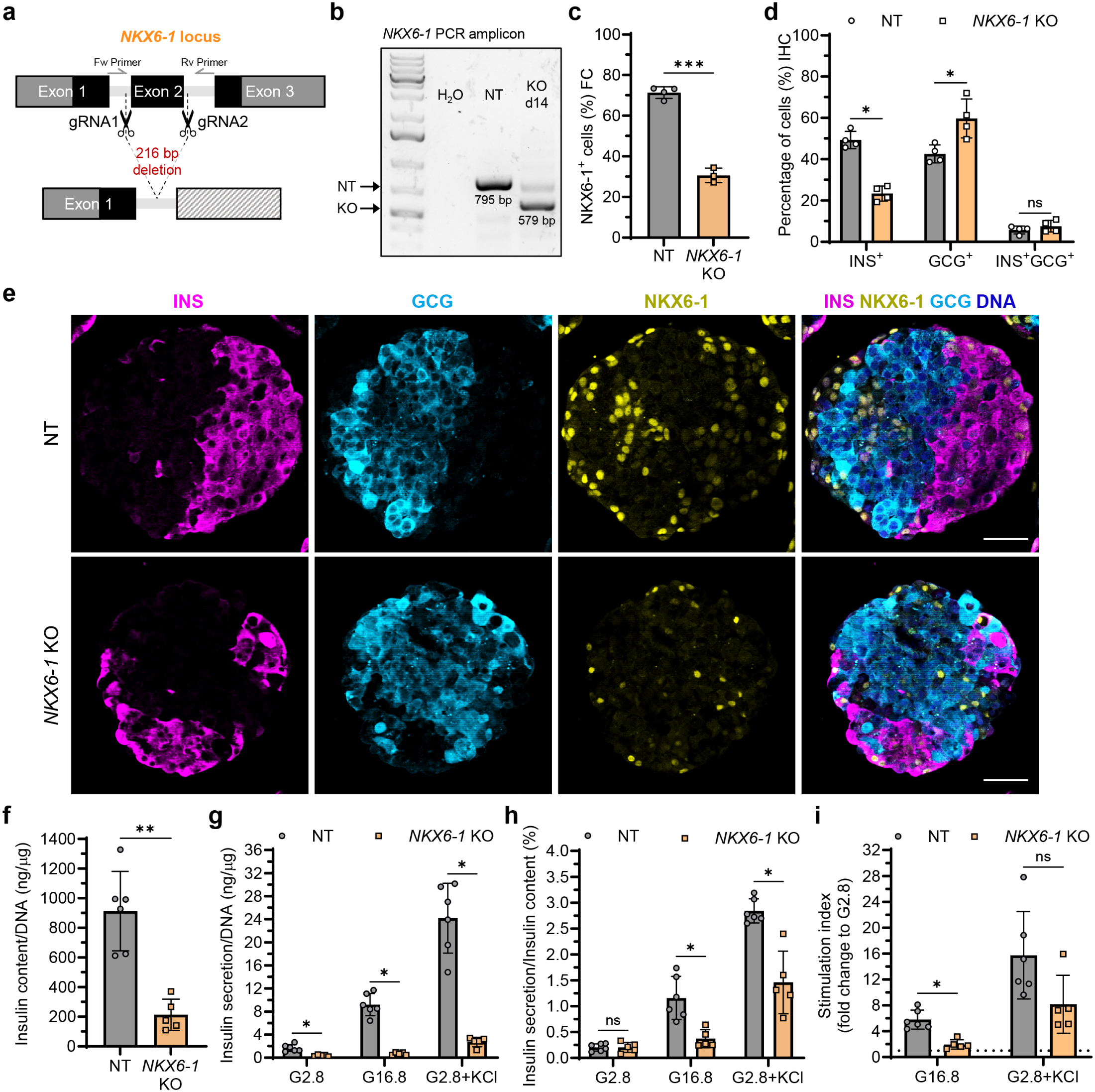
Cas9-EDV mediated knockout of the beta cell transcription factor *NKX6-1*. **a**, Schematic of *NKX6-1* locus with cutting gRNA target sites and deletion size shown. Out of frame exon is indicated as a striped box. **b**, *NKX6-1* PCR amplicons for NT and *NKX6-1* KO SC-islets 14 days after EDV transduction, NT control and knockout band sizes shown. **c**, Flow cytometry quantification of NKX6-1+ cells (n = 4 for NT and n = 3 for *NKX6-1* KO). **d**, immunohistochemistry quantification for insulin (INS)+, glucagon (GCG)+ and INS+GCG+ cells at stage 7 week 4 (S7W4) for NT and *NKX6-1* KO SC-islets (n = 4). **e**, Immunohistochemistry for INS+, GCG+ and NKX6-1+ cells for NT and NKX6-1 KO SC-islets at S7W4. Scale bar = 50 µm. **f**, Insulin content of NT and *NKX6-1* KO SC-islets at S7W4 normalized to the DNA content of SC-islets cells (n = 6 for NT and n = 5 for NKX6-1 KO). **g**,**h**, Static glucose stimulated insulin secretion assay for *NKX6-1* KO SC-islets from low (2.8 mM) to high (16.8 mM) glucose concentration, then depolarization (2.8 mM glucose + 30mM KCl), normalized to the DNA of SC-islets (g) and insulin content (h) (n = 6 for NT and n = 5 for *NKX6-1* KO). **i**, Stimulation index of high glucose (16.8 mM) and KCl depolarization (30 mM KCl) presented as fold change of insulin secretion compared to the low glucose for NT and *NKX6-1* KO SC-islets at S7W4 (n = 6 for NT and n = 5 for *NKX6-1* KO). All data are presented as mean ± SD, n indicates independent EDV-transduced SC-islets, from at least three independent differentiation experiments, with statistical significance determined by Welch’s t-test (c), Mann–Whitney test (d,f,g,h,i), *P < 0.05; **P < 0.01; ***P < 0.001.

**Figure S3.**
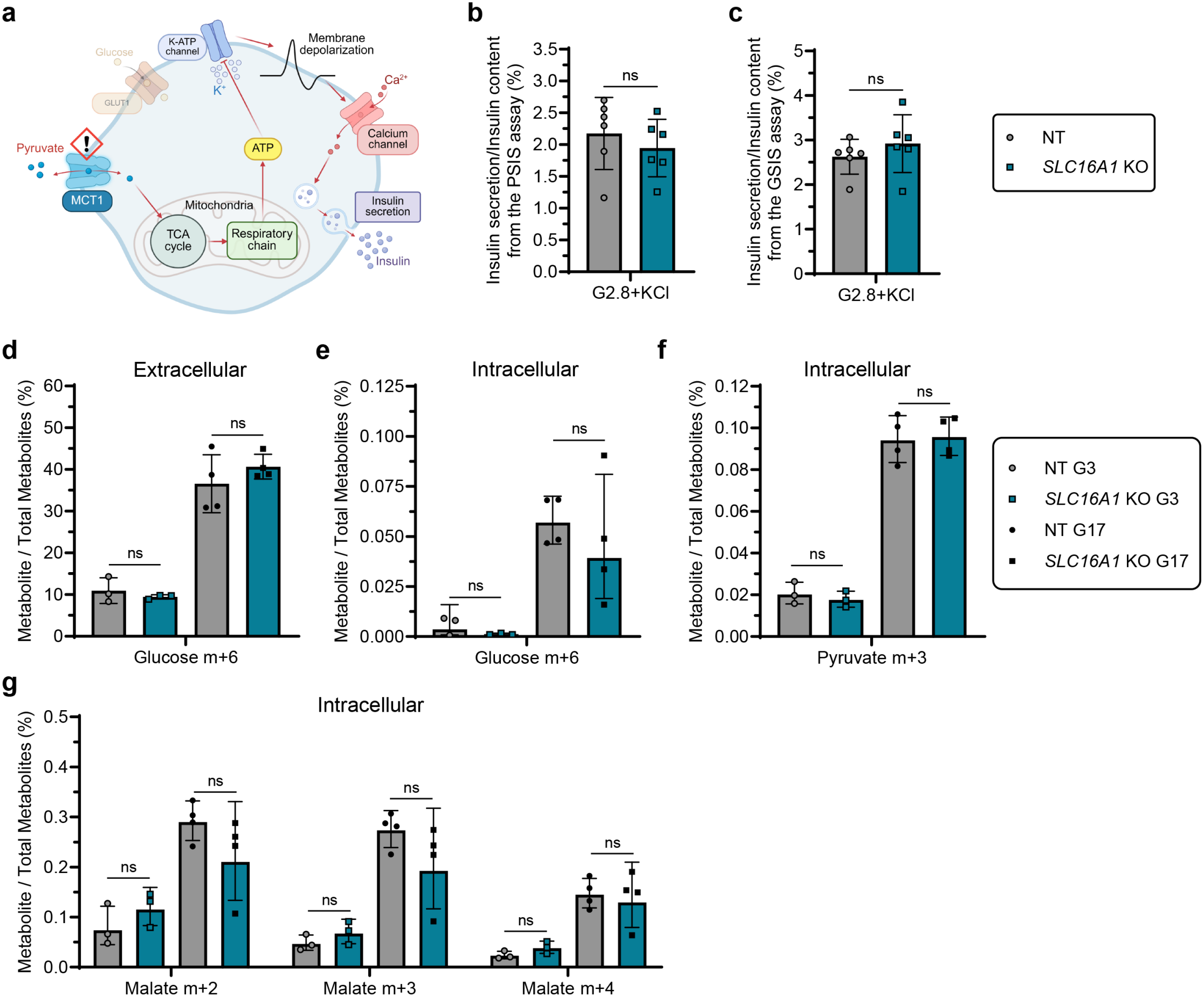
Functional characterization of MCT1-deficient stem cell-derived beta cells by insulin secretion and glucose metabolism analyses. **a**, Schematic of MCT1-mediated pyruvate uptake and metabolism in stem cell derived-beta cells, stimulating insulin secretion. Panel created using BioRender. **b**, Continuation of Figure 2e showing static insulin secretion assay using 2.8 mM glucose + 30 mM KCl for depolarization of NT and SLC16A1 KO SC-islets following the PSIS assay, normalized to the insulin content of SC-islets (n = 6). **c**, Continuation of Figure 2f showing static insulin secretion assay using 2.8 mM glucose + 30 mM KCl for depolarization of NT and SLC16A1 KO SC-islets following the GSIS assay, normalized to the insulin content of SC-islets (n = 6). **d–g** Percentage of labelled metabolite to the total pool of metabolites detected for extracellular glucose (m+6) in media (d), intracellular glucose (m+6) (e), intracellular pyruvate (m+3) (f), intracellular malate (m+2, m+3, m+4) (g), measured for NT and SLC16A1 KO SC-islets at low (3 mM; n = 3) and high (17 mM; n = 4) ^13^C_6_ labelled glucose treatment. All labelled metabolites are measured and reported as relative abundance, defined as the peak area of the labelled isotopologue divided by the summed peak area of all detected metabolites in the same sample (%). All data are presented as mean ± SD, n indicates independent EDV-transduced SC-islets, from at least three independent differentiation experiments, with statistical significance determined by Mann–Whitney test.

**Figure S4.**
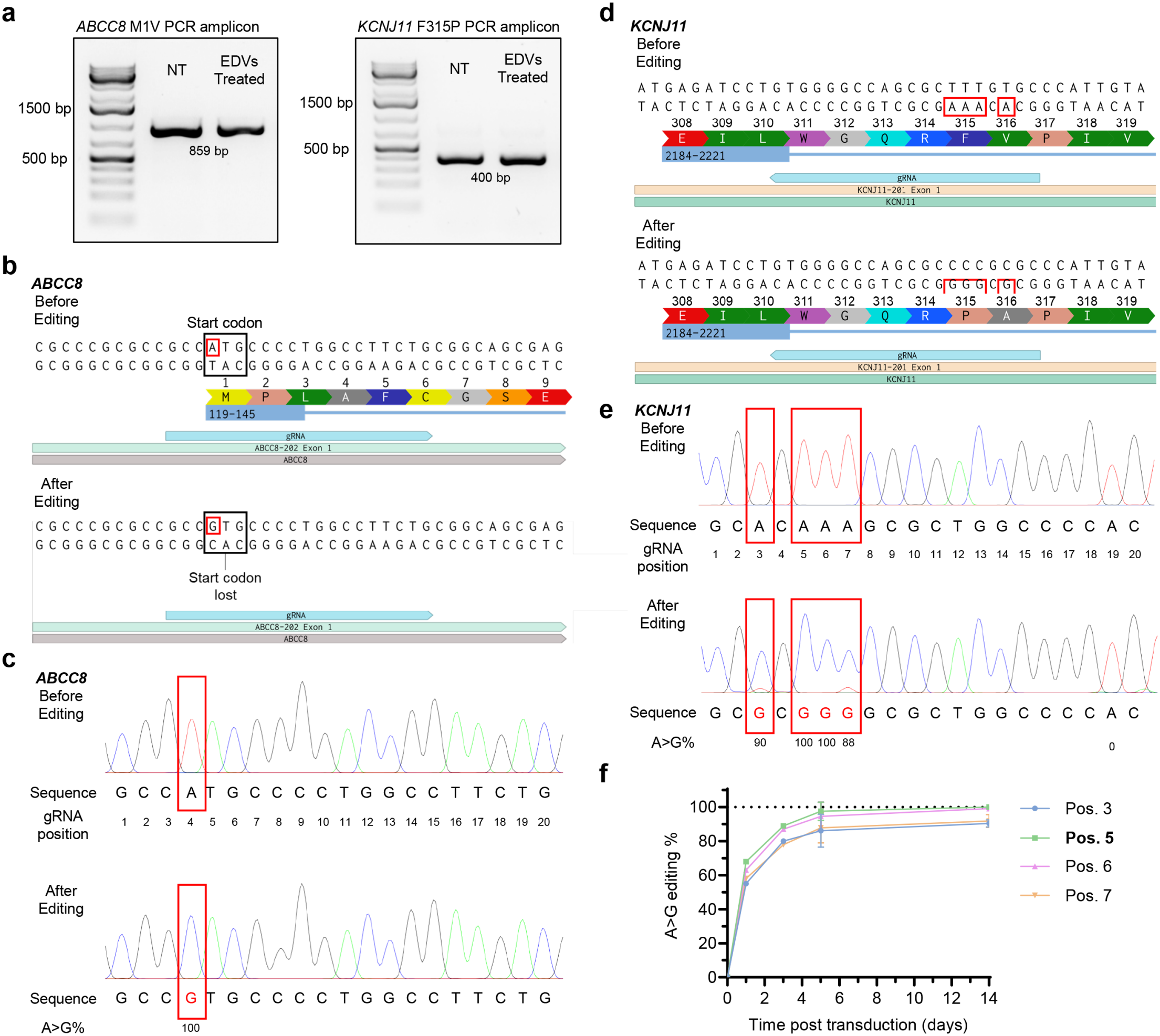
Efficient adenine base editing of disease-associated variants in *ABCC8* and *KCNJ11* in SC-islets. **a**, PCR amplification of *ABCC8*^M1V^ and *KCNJ11*^F315P^ loci for NT and EDV-treated SC-islets at stage 7 week 2 (S7W2). b, Schematic of the genomic site of the *ABCC8*^M1V^ variant before and after base editing, showing gRNA binding site and the targeted adenine indicated in red. c, Sanger sequencing chromatogram of the *ABCC8*^M1V^ variant before and after base editing, showing percentage of editing efficiency (A>G%). d, Schematic of the genomic site of the *KCNJ11*^F315P^ variant before and after base editing, showing gRNA binding site and the targeted adenines indicated in red. e, Sanger sequencing chromatogram of the *KCNJ11*^F315P^ variant before and after base editing, showing percentage of editing efficiency (A>G%). f, A>G editing efficiency rate of *KCNJ11*^F315P^variant showing edited adenines in different positions of the target sequence, quantified with EditR from Sanger-sequenced PCR amplicons (n = 1–5).

**Figure S5.**
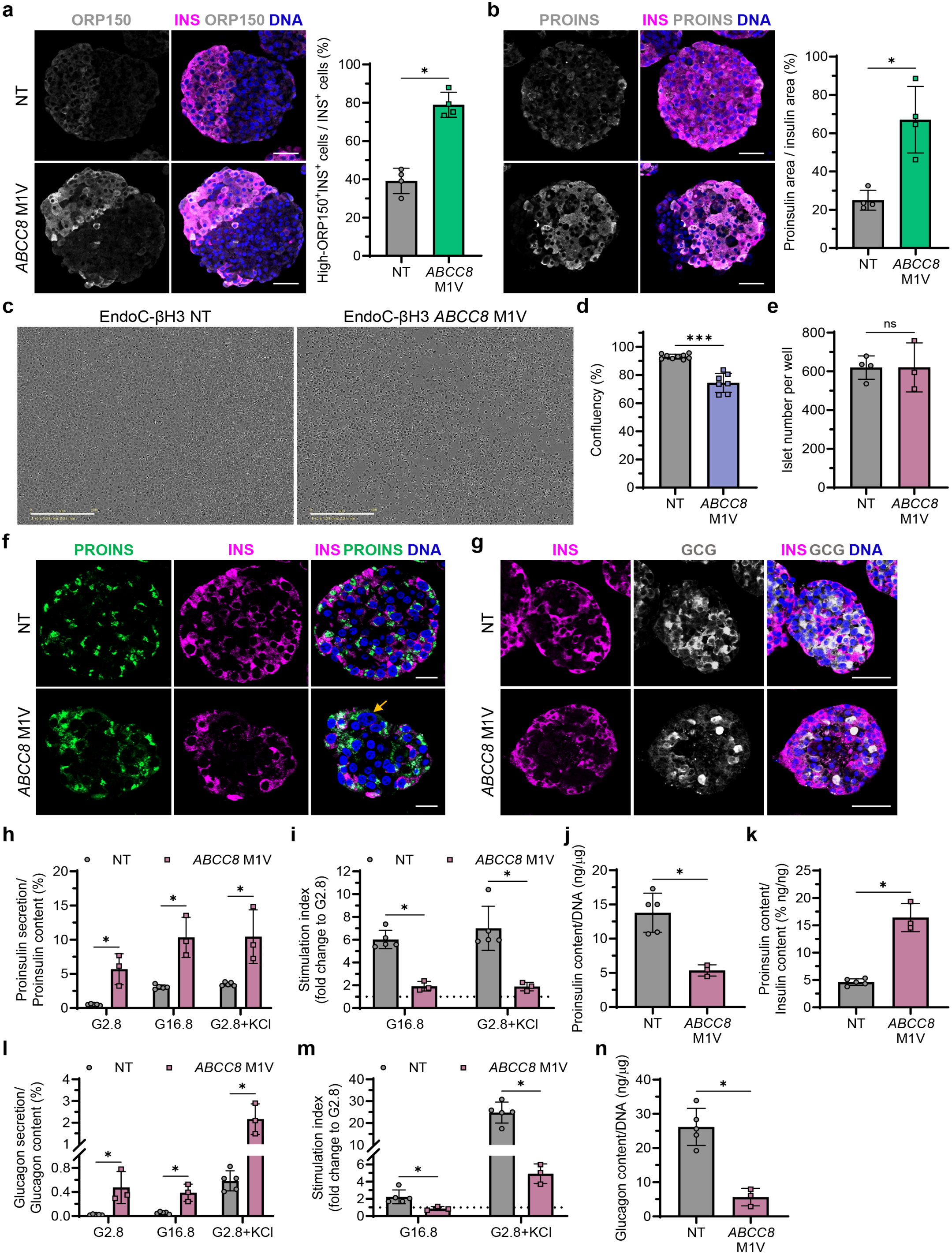
ER-stress, proinsulin accumulation, and functional characterization of ABCC8M1V SC-islets, EndoC-βH3 cells and primary human islets. **a**, Immunohistochemistry staining for ORP150+ and insulin (INS+) cells, scale bar = 50 µm, with quantification of percentage of high-ORP150+ cells per total number of INS+ cells for NT and ABCC8M1V SC-islets at S7W4 (n = 4). **b**, Immunohistochemistry for proinsulin (PROINS)+ and insulin (INS+) cells, scale bar = 50 µm, with quantification of percentage of PROINS+ area per total insulin area for NT and ABCC8M1V SC-islets at S7W4 (n = 4). **c**, Brightfield images of NT and ABCC8M1V EndoC-βH3 cells. Scale bar = 400 µm. **d**, Confluency percentage quantification of NT and ABCC8M1V EndoC-βH3 cells 7 days after EDV transduction (n = 7–9). **e**, Islet number quantification for NT and ABCC8M1V human islets 7 days after EDV transduction (n = 3–4). **f**, Immunohistochemistry for PROINS+ and INS+ cells for NT and ABCC8M1V human islets 7 days after EDV transduction. Yellow arrow indicates a beta cell with nucleomegaly in ABCC8M1V human primary islets. Scale bar = 20 µm. **g**, Immunohistochemistry for INS+ and glucagon (GCG)+ cells for NT, ABCC8M1V human islets 7 days after EDV transduction. Scale bar = 50 µm. **h**, Static proinsulin secretion assay of human islets 7 days post EDV transduction at low glucose, followed by high glucose, and then depolarization, normalized to the proinsulin content of the human islets (n = 3–5). **i**, Proinsulin stimulation index of high glucose, and KCl depolarization presented as fold change of proinsulin secretion compared to the low glucose for NT and ABCC8M1V human islets (n = 3–5). **j**, Proinsulin content of NT and ABCC8M1V human islets normalized to the DNA content of human islets (n = 3–5). **k**, Proinsulin content (ng) of NT and ABCC8M1V human islets normalized to the insulin content (ng) of human islets (n = 3–5). **l**, Static glucagon secretion of human islets 7 days post EDV transduction from the same samples as in GSIS, at low glucose, followed by high glucose, and then depolarization, normalized to the glucagon content of the human islets (n = 3–5). **m**, Glucagon stimulation index of high glucose, and KCl depolarization presented as fold change of glucagon secretion compared to the low glucose for NT and ABCC8M1V human islets (n = 3–5). **n**, Glucagon content of NT and ABCC8M1V human islets normalized to the DNA content of human islets (n = 3–5). All data are presented as mean ± SD, n indicates independent EDV-transduced cells, with statistical significance determined by Mann–Whitney test. *P < 0.05; **P < 0.01; ***P < 0.001.

**Figure S6.**
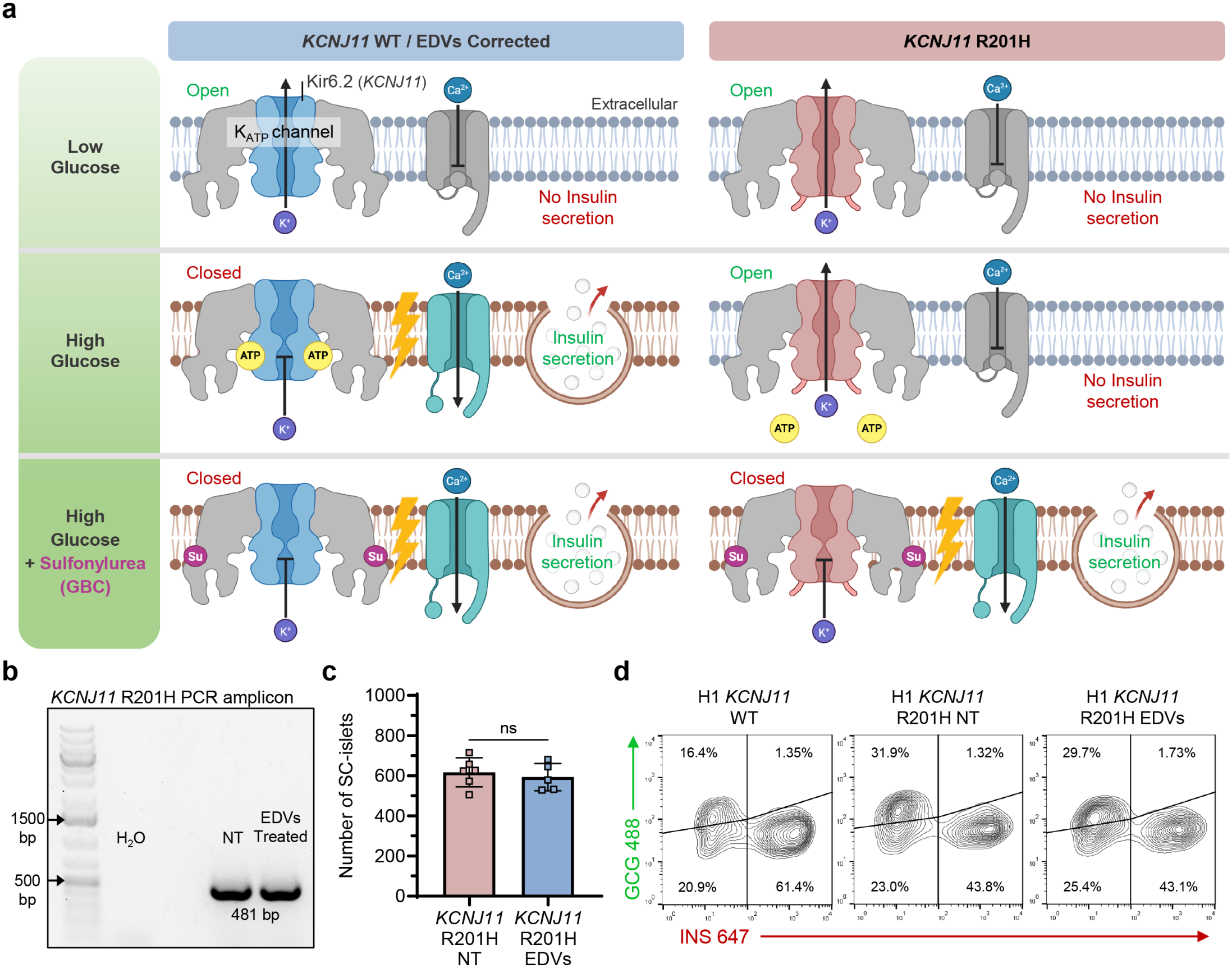
Generation and characterization of *KCNJ11*^R201H^-corrected SC-islets and assessment of endocrine cell composition. **a**, Schematic of KATP channel function in wildtype and *KCNJ11*^R201H^ variant-carrying beta cells. Panel created using BioRender. **b**, PCR amplification for *KCNJ11*^R201H^for NT and EDV-treated SC-islets. **c**, SC-islets number quantification for *KCNJ11*^R201H^ NT and *KCNJ11*^R201H^ after EDV transduction at stage 7 week 4 (S7W4) (n = 6). Data is presented as mean ± SD, statistical significance was measured using Mann–Whitney test. ns, non-significant. **d**, Flow cytometry analysis for insulin (INS)+, glucagon (GCG)+ cells for H1 WT, NT *KCNJ11*^R201H^ and EDV-treated *KCNJ11*^R201H^SC-islets at S7W4.

## Notes

### Competing Interest Statement

The authors have declared no competing interest.

